# Heatwaves drastically alter collective social behavior and the brain transcriptome of worker bumblebees

**DOI:** 10.64898/2026.12.10.773008

**Authors:** Nastacia L. Goodwin, Keon Louie, Curtis Atkisson, Scott C. Sterrett, Thwishaa Mehta, E.P. Charles, Aimel Rai, Z Yan Wang

## Abstract

The dramatic rise in global temperatures and frequency of heatwaves due to climate change has significantly affected insect pollinators crucial for ecosystem health. Bumblebees live near their thermal maxima and are particularly at risk from increased temperatures. While several studies have focused on bumblebee behavior at maximum critical temperatures, ranging from 40°C-55°C, temperatures as low as 32°C-36°C can cause brood abandonment, reduced pollen carrying capacity, and altered morphology - all of which can negatively impact colony longevity and production. Despite this, we lack critical understanding of the impacts of sublethal heatwaves on collective social behavior and gene expression in the brain. Here, we use social network analysis and RNA-sequencing to investigate the in-nest impacts of ethologically relevant heatwaves and an overnight recovery period in the common eastern bumblebee (*Bombus impatiens*). We show that heat-treated bees drastically alter their locomotion and space use while becoming more interconnected, but return to baseline levels throughout recovery. Despite behavioral recovery, we find broad differential gene expression between groups, characterized by gene module differences related to protein folding and degradation, metabolism, and oxidative phosphorylation. This research highlights striking behavioral plasticity in bumblebees, and provides future paths of investigation for the neurobiological impacts of heat exposure.

## Introduction

The frequency and intensity of global heatwaves have increased substantially over the last several decades as a major consequence of climate change[1]. These extreme temperature events pose an increasing threat to insects, including social insect pollinators whose survival depends on successful interactions among nestmates. Bumblebees are essential to the resilience of ecosystems[2], significantly contributing to the pollination of native plants and agricultural crops[3]. However, many bumblebee species are experiencing population declines associated with climate change, agricultural practices, and habitat loss. Of the 68 global species assigned a conservation status by the IUCN Red List of threatened species, 38% are considered near threatened, conservation dependent, vulnerable, endangered, or critically endangered[4].Many insects respond to climate change by shifting geographic range or altering their seasonal activity to access cooler temperatures. Bumblebees, however, have demonstrated limited changes in either of these parameters, and their range is shrinking at their southern, hotter extremes[5]. Understanding how increasing temperatures impact bumblebee social behaviors and their associated neurobiology is critical for understanding their resilience or susceptibility to ongoing climate change.

The common eastern bumblebee (*Bombus impatiens*), a widespread native pollinator of eastern North America, provides an opportunity to investigate how social insects respond behaviorally and neurobiologically to increasing heat stress. *B. impatiens* has been introduced beyond its typical range through commercial pollination, but native populations are increasingly exposed to rising temperatures and heatwaves. Like many bumblebee species, *B. impatiens* already live near the upper limits of their preferred thermal range in the summer months. Even mild heatwaves can push bumblebees into behaviorally altering temperature ranges. Between 2020 and 2026, heatwaves reaching or exceeding 32°C, but remaining below critical maximum temperatures, occurred throughout the native range of *B. impatiens*[6]. These sublethal temperatures can induce brood abandonment[7], alter foraging behavior[8,9], and increase metabolic demands[9]. Although the direct physiological impacts of heatwaves on bumblebees and other insects have received considerable attention, much less is known about how bumblebees behaviorally and neurobiologically respond to, and recover from, ethologically-relevant sublethal heatwaves.

Unlike solitary insects, bumblebees have the potential to buffer against environmental stressors through behavioral changes at both the individual and collective levels. Bumblebees are annually eusocial: the queen focuses her efforts on reproduction and her daughters are the workers who acquire food, care for brood, and defend and thermoregulate the colony[10]. Thermoregulation can include tactics such as evaporative cooling, the movement of hot liquids away from brood, fanning, and leaving the hive. Understanding how workers modify their behaviors during and after sustained heat exposure is critical for identifying the limits of behavioral adaptation to climate change. Several transcriptomic studies have been conducted at the critical maximum temperatures (40-55°C) of *B. impatiens*, at which bees begin to lose muscle control and approach heat stupor. These studies highlight the negative impacts of extreme heat exposure, which leads to reactive oxygen species production and protein misfolding[9,11–14]. Transcriptomic responses to ethologically relevant heatwaves, especially at recovery timepoints, are less understood.

Here, we investigate the behavioral and neurotranscriptomic impacts of 6-day sublethal heatwaves and an overnight recovery period in *B. impatiens* (Figure S1). We use machine-detected head-to-head antennation as a measure of social interaction. Antennation is an enriched behavior in the nest[15], where bees live in the dark and largely rely on antennation for tactile and chemical signaling[16]. Using antennation bouts as edge weights, we show that species-typical social network properties are significantly disturbed during 34°C heatwaves but, surprisingly, are largely recovered after an overnight return to normal temperatures. Despite the bees’ behavioral plasticity, bulk RNA-sequencing identified wide-spread gene- and gene module-level expression differences related to protein folding and degradation, metabolism, and oxidative phosphorylation that persisted during the recovery window. Overall, we find that modest, ethologically relevant, heatwaves impact both collective social behavior and brain gene expression in bumblebees. This research highlights striking behavioral plasticity in bumblebee social networks, and provides future paths of investigation for the neurobiological impacts of heat exposure.

## Methods

### Animals and experimental housing

We obtained three established queenright Natupol Excel Observer *Bombus impatiens* bumblebee colonies from the Koppert research program (Howell, MI) between February and August 2025. Bees were housed in the dark and all husbandry was performed under red light to mimic their natural living conditions. Queenright bee hives were allowed one day after shipping to acclimate to the animal facility at ambient room temperature (20+/-1C). On day 2, colonies were anesthetized with CO2 and female worker bees were separated into queenless microcolonies[17]. We randomly selected 15 workers from the same natal colony of varying sizes, ages, and distance to the queen, and tagged each bee with a 4.5×4.5mm ArUco Tag. ArUco Tags were generated from the 4×4×50 dictionary and printed on 5 mm Matte White Terraslate waterproof menu paper. Tags were affixed to the bumblebee thorax via a small drop of Loctite super glue (Ultragel Control). The following day, control and experimental microcolonies (n=3 each) were anesthetized and reduced to 12 live workers per microcolony to give each bee adequate housing space. Microcolonies were then placed into individual incubators at 20°C, and allowed four days to acclimate to their new social habitat. After acclimation, bees underwent six days at either control (20°C) or heat (34°C) temperatures, followed by one day of 20°C recovery prior to dyadic testing and tissue collection (Figure 1). Multiple cohorts of microcolonies were run per natal colony and natal colony ID was accounted for in all analyses. Bees in the microcolonies were fed ground pollen and 40% honey water ad libitum out of 10mL refillable powder containers (Amazon item # B0D4LRFVJK). Feeders were replenished every third day under CO2 anesthesia.

**Figure 1.**
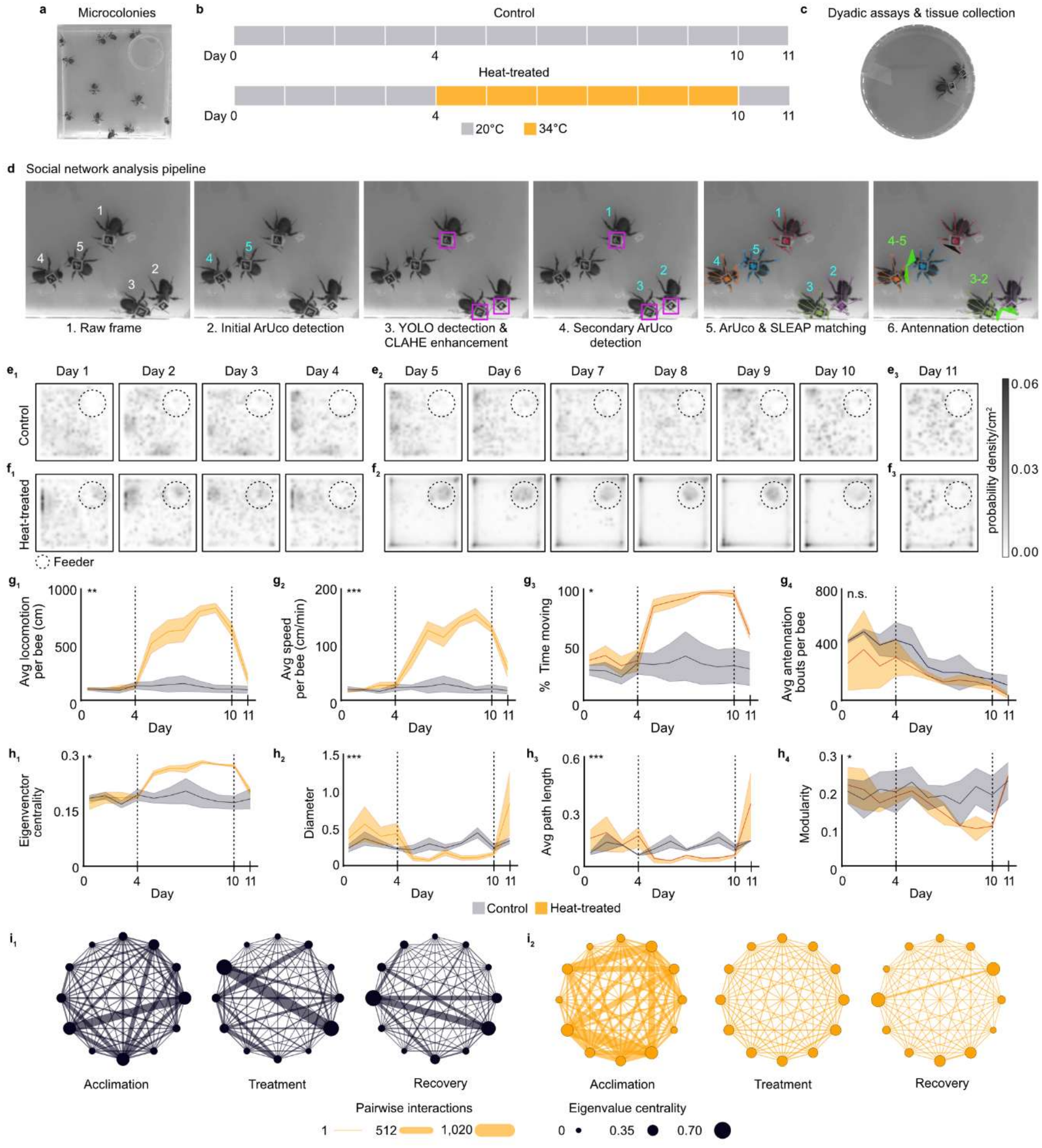
Heat-treatment acutely alters space use, locomotion, and social networks in Bombus impatiens. (a) Overhead view of queenless microcolony of 12 female worker bees. Waterproof ArUco tags are glued onto the thorax of the bees for individual identification. Feeder with 40% honey water is in the upper right corner. (b) Experimental timeline. All boxes underwent 4 days of 20°C temperatures. Boxes were then placed into either control (20°C) or heat-treated (34°C) temperatures for 6 days. On the last day, all boxes were placed back in control temperatures for overnight recovery. (c) Overhead view of 30-minute dyadic interaction assay. (d) ArUco detection pipeline. 1. In this example, five bees need to be detected (white numbers). 2. The first round of ArUco detection only captures 2 of the bees (turquoise numbers). 3. YOLO detection of tags and CLAHE image enhancement captures the remaining three bees (magenta boxes). 4. Secondary ArUco detection on the YOLO identified and enhanced bee images yields ids for the last three bees. 5. All five bees are detected (turquoise numbers) and ArUco detections are matched with SLEAP pose estimation. 6. Heuristic rules are applied to automatically detect antennation between pairs of bees (green numbers and triangles). (e1-e3) Space use averaged across control microcolonies during acclimation (e1, 20°C, days 1-4), treatment (e2, 20°C, days 5-10), and recovery (e3, 20°C, day 11). (f1-f3) In e and f, dotted circles indicate the location of the feeder as in (e) for heat-treated group. (g1-g4) Average distance, velocity, and frames moving per bee significantly increase in heat-treated microcolonies during the treatment phase (p = 0.0015; p = 0.0004; p = 0.0097, 2-way repeated measures ANOVAs). (g4) There are no significant differences in antennation bouts between groups across the experiment (p = 0.7663, 2-way repeated measures ANOVAs). (h1) Average eigenvector centrality significantly increases in the heat-treated microcolonies during treatment (p = 0.0067, GLM metric_output ~ treatment*phase + colony + (1|boxID) for all SNA metrics), and decreases in diameter (p <0.0001), path length (p < 0.0001), and modularity (p= 0.0019). (i1-i2) Example undirected sociograms (social networks) for control and heat-treated microcolonies across experimental phases. Each dot is an individual bee, with size indicating eigenvector centrality value. Each line connecting two bees represents at least one antennation bout between bees, with thicker lines indicating more interactions.

### Heatwave duration and intensity determination

While there is no universal definition of a “heatwave”, the United States National Weather Service defines them as a “period of abnormally hot weather lasting two or more days”[18] while the United Kingdom’s Met Office defines them as period of “at least three consecutive days with daily maximum temperatures meeting or exceeding the heatwave temperature threshold”[19]. While accelerating climate change, however, heatwaves are spreading over larger geological spaces [20] and increasing in duration [21]. Heat domes lasting a week or more have characterized many recent summers for much of the US and Europe [22,23]. We therefore exposed two pilot microcolonies each to 32°C, 34°C, and 36°C for 8 days to examine patterns in mortality. We found increased mortality starting at 6-days in 36°C heat but not 34°C. In order to examine bumblebee behavior at the edge of their sublethal heat tolerance in an ethologically relevant manner, we moved forward with a 6-day 34°C heat-treatment.

### Housing and filming equipment

Each incubator (Amazon item # B07VF42J9S) was outfitted with a Basler acA1920-150uM Python 200 camera (item number) with a Ricoh 2/3" 6.0mm F1.4 Manual Iris lens (Model # FL-CC0614A-2M, EDP# 155637) and 850nm IR light strips (Amazon item # B099N8WPRL) to enable remote top-down recording of microcolony boxes in the dark. Cameras were triggered via custom Bonsai (2.7.2) code with Pylon Viewer 7 (7.1.0.25066) recording settings. Microcolony boxes measured (15×15×2.7cm) and walls, lid, and floor were laser cut out of clear 1/8” acrylic. Each microcolony had a sliding door and ventilation holes. For social network analysis, bees were recorded for 5 minutes every two hours at 30FPS for the 11 experimental days. For dyadic assays, pairs of bees in a 10mmx100mm petri dish and recorded for 30 min. Stable incubator temperature was confirmed via continuous 24 hour/day temperature tracking using a 4-channel thermocouple thermometer (Amazon item # B0C3CHBJBM).

### Tracking individual bee identities within the nest

We used a dual-pronged approach for tracking identity and pose estimation across our videos. For pose estimation, we used an 11-body part pose model created in SLEAP[24] trained to identify the antennae, legs, head, tag, and stinger on each bee. To assign and track the individual identities of bees across frames, we used a combination of basic ArUco[25] detection and YOLO[26]-assisted tag detection and image enhancement. ArUco detection on whole video frames did not sufficiently capture all 12 ArUco tags per microcolony with high fidelity, despite creating ground truth lists of tag IDs per microcolony, likely due to lighting and video resolution. To increase our detections and accuracy, we trained a YOLO model to identify tags and create bounding boxes around them, which we then subjected to CLAHE image enhancement. We then reran ArUco detection on the raw and CLAHE tag crops and used the highest probability detection ID that existed within our ground truth list. We originally used four different image enhancement styles (inversion, CLAHE[27], CLAHE inversion, or sharpening), but raw and CLAHE were sufficient for detection in the vast majority of images. The ArUco detections were in the same coordinate system as the SLEAP identifications, and ArUco and SLEAP tag detections were paired via adaptive Mahalanobis matching. In frames with duplicate bee IDs, we kept the ID instance with the highest confidence. Next, we used trajectory information to interpolate gaps in tracking data where tags were not detected using Kalman models and an RTS smoothing pass. This resulted in videos with individual bees and their poses tracked across frames.

We next calculated head-to-head antennation using heuristic rules. We created a custom Python script that calculated triangles made up of the head and antennae detections for each bee. In cases in which antennae or head points were missing due to bee posture, we created triangles by anchoring a synthetic triangle to the head or tag of each bee. Synthesized triangles were sized based on the median triangle size for each bee. Antennation occurred when the triangles of two bees overlapped or were within 0.1cm of each other for 3 consecutive frames or greater. This method led to a precision of ∼0.67 as calculated by the hand scoring of 1,000 random video frames. Additionally, within the 50 hand-scored SNA videos for Figure S2, the R^2^ was 0.757, p<0.0001.

### Social network analysis

Individual undirected antennation bouts (3 consecutive frames or greater) were identified per 5-minute video for each possible pair of bees. We used Networkx in Python to calculate eigenvector centrality, diameter, average path length, and modularity for each bee in the largest connected component. Eigenvector centrality is a measure of how influential a bee is within an influential network. Diameter is the largest number of steps of communication from one bee to another. Average path length is the average number of steps of communication between all bees in each network. Modularity is a measure of how sub-divided the network is into smaller units: modularity values near zero indicate that the division of groups is not different from random. We averaged these data across all videos per day within each microcolony and compared the average daily values with a generalized linear mixed model in lme4 as follows: glmer(metric_output ∼ treatment*phase + colony + (1|boxID), data = dataset, family = Gamma(link = “log”).

### Transition analysis

For each microcolony, we hand annotated 11 behaviors (c-position, fanning, grooming, adjacent, antennate, bite, nudge, sting, wrestle, leg lift, and mandible open) for one time-matched video per day for the bee with the highest eigenvector centrality on day 1. For each session, we built a count matrix of transitions between individual and combined behavioral states (n = 21: adjacent, antennate, bite, c-position, fanning, grooming, leg lift, mandible open, nudge, sting, wrestle, adjacent + antennate, adjacent + fanning, adjacent + grooming, antennate + bite, antennate + fanning, antennate + grooming, antennate + wrestle, bite + mandible open, fanning + grooming, fanning + wrestle). A transition was counted for behaviors occurring within 5 seconds of each other. Count matrices were normalized to transition probabilities using the posterior mean under a symmetric Dirichlet(alpha) prior per row. The distance between two sessions was defined as the weighted average, (weighting row i by the combined number of observed transitions out of state i in the two sessions being compared (counts1[i] + counts2[i])) across rows of the Jensen-Shannon distance between corresponding rows. We then ran a permutation test (10,000 permutations) assessing the between-group mean distance minus the average within-group mean distance for p-value.

### Dyadic scoring

Pairs of bees from the same treatment group (control paired with control or heat-treated paired with heat-treated) were placed in 10mm x100mm petri dishes and filmed from above for 30 minutes. Videos were hand-scored for the behaviors of interest as above for the transition analysis (Ethogram Figure S5, Video examples Figure S6) by trained observers in BORIS.

### RNAsequencing tissue processing

Animals were euthanized via decapitation following dyadic testing. We then opened the bumblebee head capsules using scalpel blades in a dissection dish over a dry ice bath and placed the brain with associated muscle tissue and cuticle in 0.5mL RNAlater-ICE at -20°C for 12-16 hours. The following day, we separated the brain from all non-neuronal elements in a dissection dish over wet ice prior to placing the brains into 100uL Trizol (item). We then used the Zymo DirectZol kit (R2052) according to kit instructions to isolate RNA. We nanodropped (NanoDrop Lite 3002) each sample in triplicate and calculated the average concentration, and sent each sample in for tapestation analysis at the Fred Hutchinson Genomic Core. Tapestation samples with RNA integrity numbers above 8 were included in further analysis.

### SMART-Seq Pro Library Preparation and Sequencing

Library preparation and Sequencing was performed at the Fred Hutchinson Cancer Center Genomics and Bioinformatics Core, Seattle, WA. Total RNA isolated from *Bombus impatiens* was normalized to a concentration of 1 ng/µL and 10 µL of each sample were transferred to wells on a 384-well source plate (Thermo Fisher Scientific, Waltham, MA). The following steps used reagents supplied with the SMART-Seq Pro Application Kit – 2 Chip (Takara Bio USA P/N 640257, San Jose CA). First, a 6X dispense master mix containing 2.4 U/µL RNase Inhibitor, 0.06% BSA, and 6X Second Diluent was prepared and 2 µL of this was added to each well on the 384-well source plate and mixed by pipetting. Liquid contents were collected by briefly centrifuging the plate. Samples were then immediately dispensed into a 5184-nanowell 350v Chip using the iCELL8 cx Single-Cell System such that each sample was dispensed into 12 replicate wells on the nanowell chip. All subsequent steps were conducted according to the manufacturer’s instructions for the SMART-Seq Pro Application Kit. After extraction from the chip, libraries were quantified using the KAPA Library Quantification Kit for Illumina (Kapa Biosystems, Wilmington, MA). Library size was confirmed using a 4200 TapeStation (Agilent, Santa Clara, CA). The library was then sequenced on two lanes of a NovaSeq X Plus 10B flow cell (Illumina, San Diego, CA) using a paired-end 150 base-pair sequencing configuration.

### SMART-Seq data analysis pipeline

Initial trimming and quality control of the paired read files was conducted using fastp[28], followed by cutadapt[29] to remove remaining Clontech SMART CDS Primer II A sequences. We aligned resultant sequences to the *Bombus impatiens* 2.2 genome (NCBI RefSeq assembly GCF_000188095.3) using STAR[30], and used featureCounts[31] to extract reads per gene per bee. FastQC[32] and MultiQC[33] were run at each relevant step to assess read and alignment quality. 13 samples were removed from analysis due to non- or mis-clustering in PCA, low total reads, or outlying raw counts across genes, leaving 78 total samples for analysis (n = 34 control, 44 heat-treated). Genes with less than 35 samples with at least 10 counts were filtered out of the dataset to increase downstream analysis speed. We accounted for known batch effects due to dissection day and natal colony, as well as unknown covariate batch effects as determined by the RUVSeq package[34] using RUVg. Due to robust separation via PCA and to avoid overfitting, our final design model for DESeq2[35] analysis included temperature, colony, dissection day, and covariate term 1. The DESeq2 results object was created using a false discovery rate of 0.05, using Benjamini-Hochberg correction. This resulted in 1,125 upregulated genes in the heat condition, and 1,260 genes that were down-regulated in heat compared to control (2,385 total).

### WGCNA and preservation analysis

We performed the variance stabilization transform on all gene counts, followed by removing known and unknown batch effects as above. We then performed WGCNA[36] analysis on the top 25% most variable genes. Under the assumption that genes which share expression patterns are more likely to be involved in the same biological functions, WGCNA clusters functionally correlated genes into “gene modules” and creates a network of these modules. We used a power threshold of 10 and a cut height of 0.995. We merged modules with eigengene correlations of 0.70 or higher for a total of 13 modules. We next used the modulePreservation function[37] to understand which of our gene modules were least versus most preserved between groups. Modules with a low median rank and high Z-summary score were considered well preserved.

### Module KEGG enrichment analysis

We analyzed KEGG pathway enrichment analysis per module using g:Profiler[38]. All genes assigned to the module were placed into g:Profiler, and pathway enrichment significance was calculated using the g:Profiler set counts and sizes method (g:SCS) with alpha = 0.05.

## Results

### Heat-treatment acutely alters space use, locomotion, and social networks in *Bombus impatiens*

During the 4 day acclimation period, bees in both conditions distributed themselves throughout the enclosure, maintaining similar spatial occupancy patterns (Figure 1e1, 1f1). In contrast, six days of heat exposure produced a persistent reorganization of space use (Figure 1e2, 1f2). Heat-treated bumblebees congregated along the enclosure edges and around the honey-water feeder. Heat exposure also significantly increased locomotor activity levels, including total locomotion (p < 0.001, Figure 1g1), speed (p < 0.001, Figure 1g2, Figure S4), and the percentage of frames spent moving (p < 0.01, Figure 1g3). The heat-induced shifts in spatial occupancy and activity levels persist across all 6 days of treatment, then rapidly reverse to baseline during the 24 hr recovery period at 20°C (Figure 1e-1h).

Conversely, the average number of antennation bouts per bee did not differ significantly between treatment groups or across experimental days (Figure 1g4, p = 0.7663).

We next conducted social network analysis (SNA) using positive frames of antennation bouts between individuals as undirected interaction weights for four metrics (defined in methods). Control microcolonies maintain stable network properties across all 11 experimental days (Figure 1i1-3, S3). Undirected sociograms reveal dense connectivity (edges) between bees, with most individuals interacting with at least one other bee and an array of eigenvector centralities (node size) within the group that are flexible across days.

During heat treatment, the average eigenvector centrality increases, indicating that bees become more connected with influential individuals in the network (Figure 1h1, Figure S3). This pattern is illustrated by the sociograms (Figure 1j1): the node sizes in the heat-treated microcolonies equalize during treatment. Diameter (Figure 1h2) and average path length (Figure 1h3) both decrease, indicating that bees begin directly interacting with more bees. Finally, modularity also decreases significantly over time during heat treatment (Figure 1h4). As with space use and activity level data, all four network measures return to baseline within the overnight recovery period.

### Behavioral transitions, but not durations, in the nest are altered by heat-treatment

We next hand-scored 11 behaviors in one recording per microcolony per day, focusing on the bee with the highest eigenvector centrality on day one of the experiment (n = 3 per group, example Gantt plots Figure 2b-c, ethogram & videos Figures S5-6). Aggressive behaviors were rare, with only three bouts of biting identified in control bees and two bouts of stinging under heat. Other canonically aggressive behaviors, including leg lifts, nudging, and wrestling, were absent altogether in both groups.

**Figure 2.**
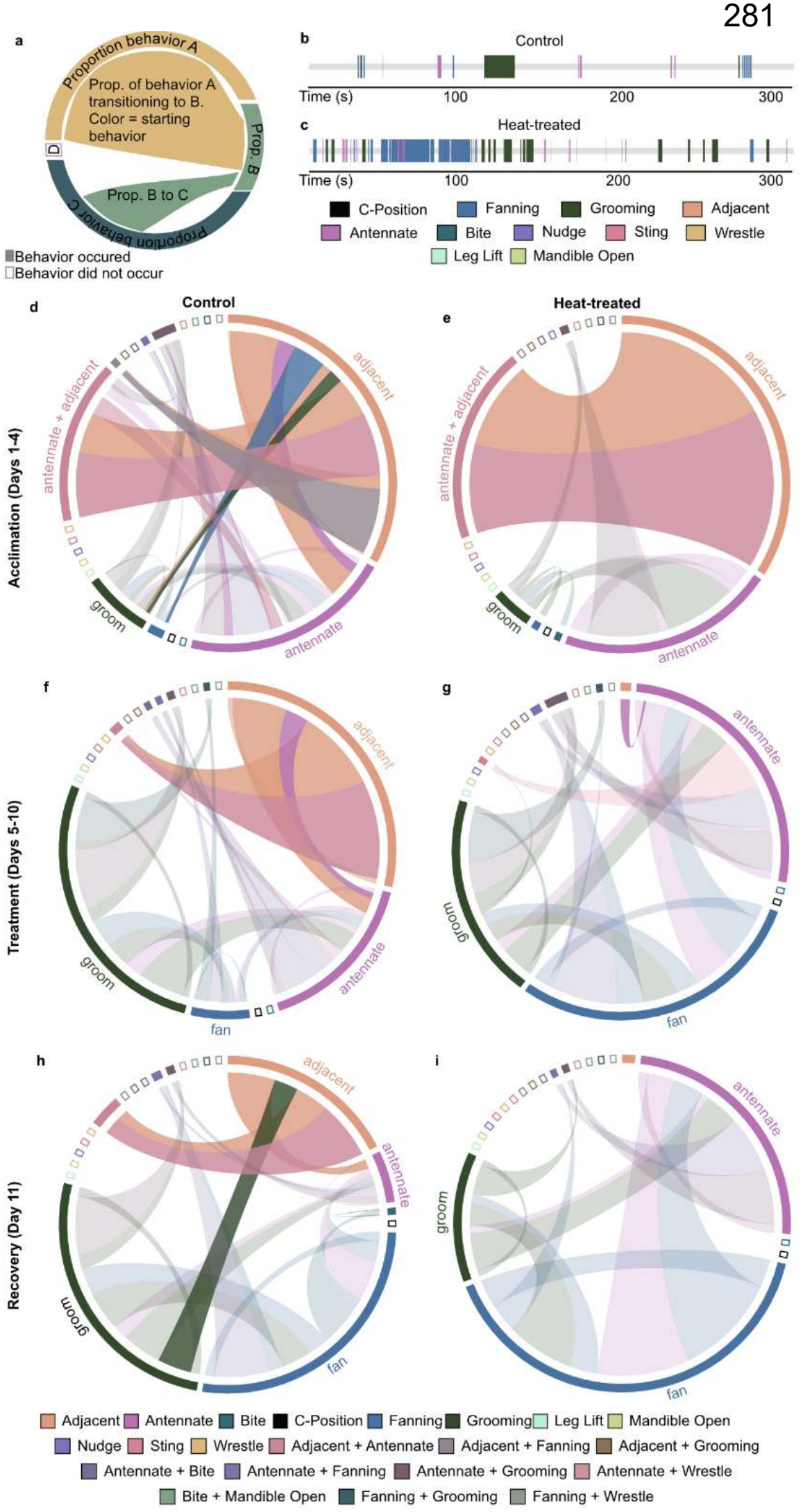
In-nest behavioral transitions but not behavioral durations are altered by heat-treatment (a) Key for reading transition plot diagrams. The empty outer bars indicate that the behavior of interest did not occur. The full outer bar widths show the proportion of behavior that was taken up by the respective behavior of interest. The inner ribbons are color coded according to the first behavior in the sequence. For example, the yellow ribbon indicates the probability of switching from behavior A to behavior B. (b-c)Representative Gantt plots for in-nest behavior of control (b) or heat-treated bees (c) with the key representing the 11 behaviors we hand-annotated. The color of the blocks indicate which behavior occurr2, and the width of each block represents the behavior’s duration. If a color is not present, the behavior did not occur for this bee in this scoring epoch. (d-i) Average transition plots for the three experimental phases in control (d,f,h) and heat-treated (e,g,i) bees. The key at the bottom of the figure represents the 11 scored behaviors plus any co-occurring behaviors. (c-d) Behavioral transition patterns did not differ between groups during acclimation (p > 0.05). (e-f) Transition matrices between control and heat-treated groups approached significance (permutation p value = 0.0521) during the treatment phase. (g-h) Behavioral transition patterns did not differ between groups during recovery (p < 0 05)

We find that there is no significant difference in transition probabilities between treatment groups in the acclimation phase (p = 0.3972), but differences during the heat-treatment phase approached significance (p = 0.0521), with changes in the proportion of adjacent behavior per group contributing to this shift. Transition probabilities did not differ significantly during recovery (p = 0.1333), though the proportion of fanning increased in both treatment groups. Notably, in the heat-treated bees, transitions into and out of adjacent behavior do not return to acclimation levels, despite no significant change in the duration of adjacency across phases.

### Dyadic behaviors reveal differences in behavioral transitions at the recovery timepoint

Within pairwise-interactions at the recovery timepoint, the proportion of time spent in individual behaviors did not differ significantly between treatment groups, but behavioral transition probabilities did (p = 0.0003, Figure 3d-e).

**Figure 3.**
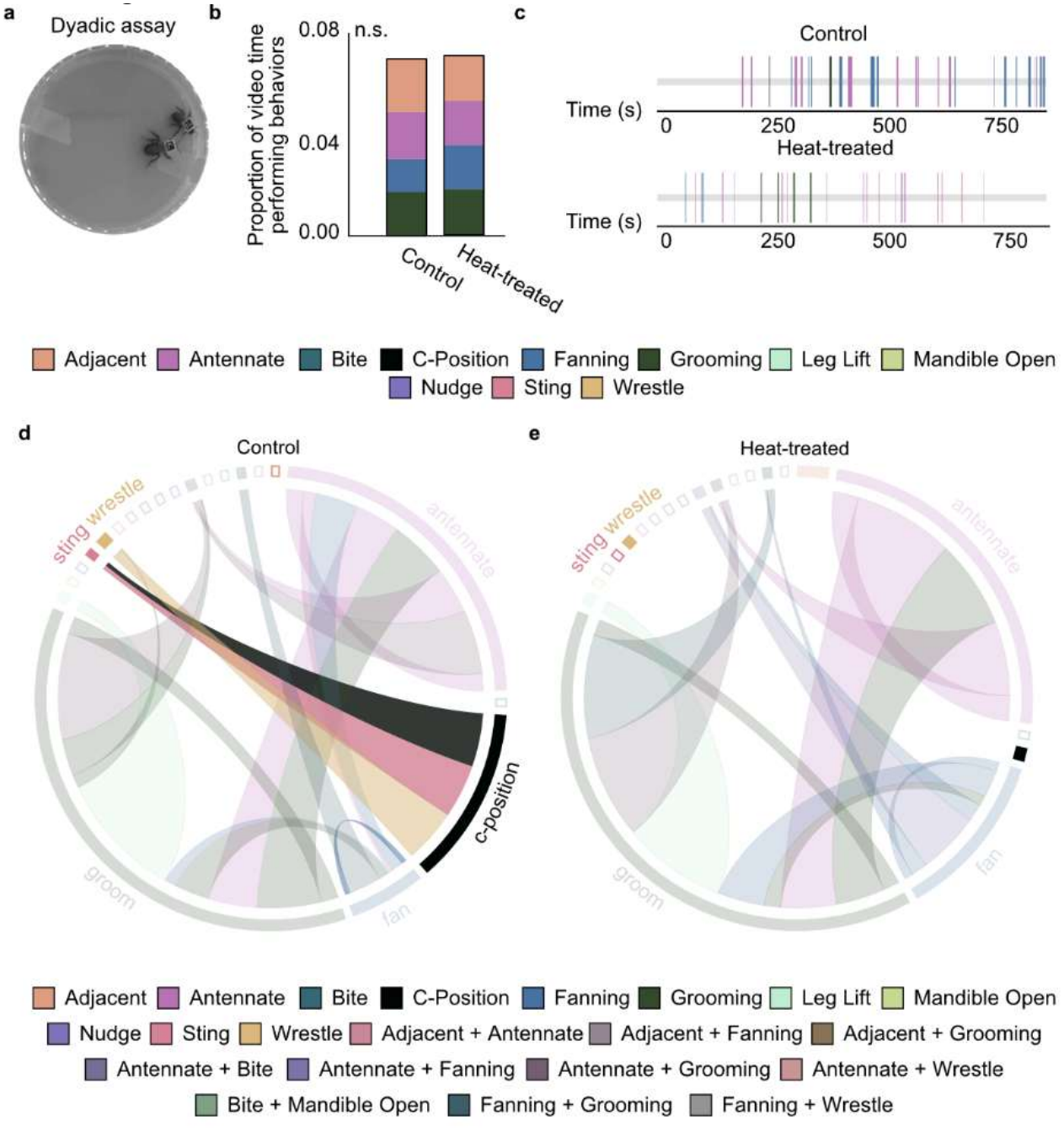
Dyadic but not in-nest testing captures differences in behavioral transitions at the recovery timepoint (a) Overview of dyadic assay arena, (b) proportion of video time performing behaviors between heat-treated and control groups did not significantly differ, (c) Representative Gantt plots for dyadic behavior of control (top) or heat-treated (bottom) bees with the key representing the 11 behaviors we hand-annotated. The color of the blocks indicate which behavior occurred, and the width of each block represents the behavior’s duration. If a color is not present, the behavior did not occur for this bee in this scoring epoch, (c-d) Average transition plots for control (c) or heat-treated (d) bee pairs. Transition matrices differed significantly (permutation test, p = 0.0003) between groups. The key at the bottom of the figure represents the 11 scored behaviors plus any co-occurring behaviors. Behaviors that occurred are indicated by solid arcs. Arc width is equivalent to that behavior/total behavior. Empty arcs indicate that the behavior did not occur. Connections between arcs indicate behavioral transitions. The color of the connection indicates initial behavior.

### A history of heat-treatment leads to widespread changes in neural gene expression

Of the 9,805 genes detected in our bulk RNA-seq analysis, 2,385 were differentially expressed between treatment groups (1260 downregulated and 1125 upregulated in heat-treated bees, Figure 4a, Figure S7). The 20 most significant differentially expressed genes (DEGs, Figure 4b) clearly distinguish treatment groups via hierarchical clustering. Within these top 20 genes, the RNA helicases DDX20-like and mov10.B1 were upregulated, as was PTGR1, which is involved in the metabolism of arachidonic acid-derived lipid mediators[39]. In contrast, ZFP37-like, associated with chromatin organization[40], and KCNIP1, which contributes to neuronal excitability[41], were downregulated. The most significant DEG, DNAJc17, a member of the HSP40 family and an HSP40 chaperone, was downregulated in heat-treated bees. In contrast, several genes involved in lysosomal degradation and protein processing, Vha16, AGA, TRIM71, and ANAPC2, were up-regulated in heat-treated bees, while USF2, a regulator of lysosomal-related transcription[42], is downregulated.

**Figure 4.**
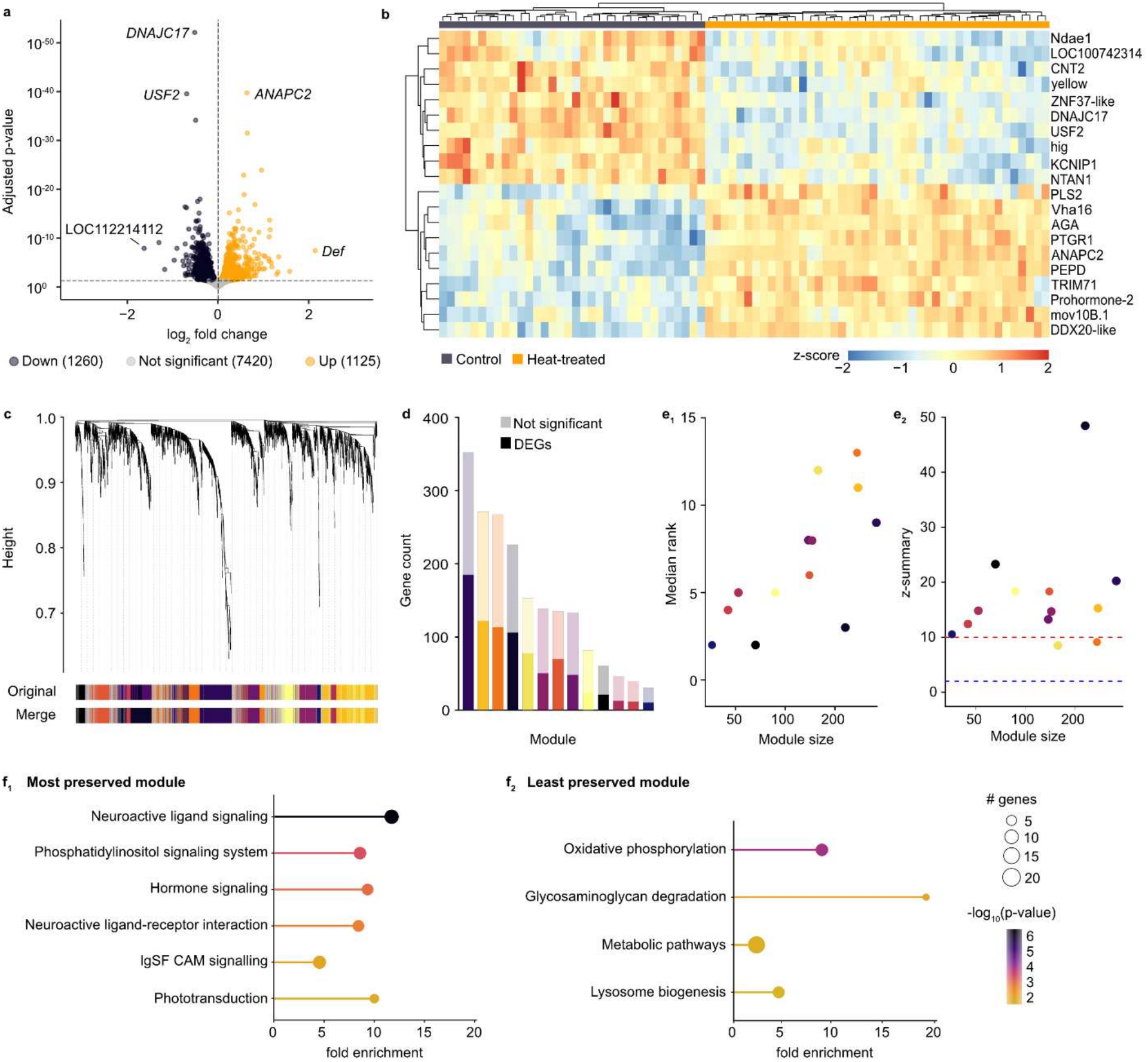
A history of heat-treatment leads to widespread changes in neural gene expression (a) Volcano plot of 9805 detected genes, with 1260 downregulated and 1125 upregulated by heal. The most significant and highest log fold change genes are labeled (p-adjusted < 0.05). (b) Heatmap and hierarchical clustering of top 20 significantly different genes. Hierarchical clustering cleanly separates the control and heat-treated groups, (c) WGCNA clustering and consolidation (merge height 0.7) of gene modules detected the expression patterns of all 9805 genes, (d) Gene counts per WGCNA module. In each module, genes that were significantly differentially expressed are indicated by dark, solid bars. All other gene members of the module are indicated by opaque bars. (e1-e2) Results of preservation analysis. Modules are considered more preserved when they have a low median rank and high z-summary. (f1) KEGG enrichment data for the most preserved module between the heat and control group. (f2) KEGG enrichment data for the least preserved module. In (f1-f2) dot size indicates number of genes, and color indicates significance.

We next performed weighted gene co-expression network analysis (WGCNA)^12^ on the top 25% most variable genes[36], which identified 13 modules (Figure 4d), with approximately half of the genes in each module classified as DEGs (Figure 4c). We next used the preservation analysis function[37] to compare modules of the control bees with those of the heat-treated bees. Most modules are strongly to moderately preserved between treatment groups (Figures 4e1-2), while two modules (dark yellow and bright orange) are not well-preserved.

KEGG enrichment analysis of the genes within these modules reveals that the most preserved module was enriched for pathways promoting neuronal signaling, including phosphatidylinositol signaling, the signaling of hormones and other neuroactive ligands, and phototransduction. In contrast, the least preserved module showed enrichment for metabolic processing, glycosaminoglycan (GAG) degradation, and oxidative phosphorylation.

## Discussion

We are quickly approaching multiple climatic points of no return [43]. Between 2022-2026, the overall global temperature was 1.41°C greater than pre-industrial levels.[44,45]. These increasing temperatures coincide with more frequent and extreme weather events including droughts, flooding, wild fires, and heatwaves, all of which pose different survival threats to animals [46]. An animal’s ability to survive climate change will ultimately depend upon their ability to shift territories or active periods to access cooler temperatures, or to phenotypically or evolutionarily adapt [47]. Social insects, which rely on division of labor to support the colony and reproduction, may have an advantage over solitary insects due to their ability to recruit additional workers to thermoregulatory behaviors [48]. To understand the limits of this behavioral adaptation, we must first understand how workers - responsible for brood care, nutritional provisioning, colony defense, and thermoregulation - are fundamentally impacted by the heatwaves that are currently occurring in their native territories.

Community space use and locomotion are important determinants of opportunities for social behaviors, and heat alters both of these parameters. Typically, bumblebee workers maintain stable spatial territories organized around the social center[7]. Heat-treatment, however, led to a sustained spatial reorganization to the periphery and feeder of the microcolony, in conjunction with increased locomotion and speed. Peripheral clustering may reflect the seeking of increased airflow or opportunities to leave the nest, while clustering around the feeder may reflect increased feeding needs or evaporative cooling opportunities. As a byproduct of this clustering, bees are more likely to physically interact, as they are moving faster within reduced space. We therefore expected to see increased antennation rates during heat-treatment. We found, however, that antennation rates between control and heat-treated bees did not differ, indicating that bees may be selective regarding their interactions under heat-treatment, even as their overall activity patterns shift. This corresponds with literature finding that some antennation types, primarily worker to queen, are enriched beyond baseline levels[15], and suggests that this behavior is not a byproduct of random contact.

Social network analysis moves beyond bulk antennation counts and allows us to examine the distribution of interactions within the microcolony. Species-typical social interactions support colony function and there is some evidence that social contact can recruit additional bees to tasks such as foraging[49,50]. Thus, gaining and understanding of social contact patterns among workers during control and heat conditions is an essential step in understanding the potential lasting impacts of heat-treatment.

Within control conditions, bees maintained fairly well-connected social groups, with many bees interacting with most other bees. During heat-treatment, all four metrics significantly changed in a manner which indicated even higher group cohesion, including more individual bee-bee interactions and less division between social groups. Overall, these findings demonstrate that while bumblebees do not alter their raw number of interactions during heat, they do demonstrate plasticity in how these interactions are distributed across the social network, becoming a more interconnected network in times of stress. The technology required to longitudinally track multiple similarly looking individuals in videos is relatively new, and as such there are few studies examining the effects of heat on social network properties through stressors or recovery. One interesting study examining the intersection of [51]microplastic and heat exposure in bumblebees found that network density (number of edges / total possible edges) typically decreases over time in control networks, but not in stressed networks [52]. These findings support our results that stressors can facilitate increased edge maintenance in social networks. Whether this persistent restructuring is beneficial or detrimental to the social group remains to be determined.

Interestingly, these changes in locomotion, space use, and social network metrics returned to baseline levels within the overnight recovery period. It is possible that this shift would transition to an under or overshooting of baseline if bees were observed for longer time periods - particularly in light of the transcriptional responses discussed below- and future studies will examine behavioral and transcriptional trajectories throughout longer recovery periods. There is precedent, however, for behavioral recovery following heat exposure. For example, in honey bees, a combined behavioral metric encompassing characteristics such as hive location, hive exits, and median speed recovers within 8 hours of a 5-hour 45°C heat-treatment[53]. True heatwaves, however, are typically minimally defined as lasting 2-3 days [18,19], while heat domes can last several days to months [18,19,51]. The moderate 6-day heat-treatment that we used in this study corresponds to 10-20% of the lifespan of an individual *B. impatiens* worker, but is a realistic single-hit seasonal stressor. Literature examining chronic thermal stress and recovery in insects has primarily focused on longer-living organisms with shorter-duration disruptions. In *Drosophila*, 12 hours of extreme cold shock leads to locomotor deficits for at least 72 hours [54]. In flour beetles, heat induced damage from 5-day heat stress caused damage to testis and sperm that recovered after 15-28 days[55]. Examining the impacts of heatwaves in a short-lived species gives us the advantage of understanding the temporal limits of behavioral rebound given naturalistic conditions.

While antennation is calculable via heuristics, there are many behaviors of interest which, for this study, still required hand-annotation. To increase the feasibility of this approach, we limited our expanded behavioral investigation to first, one in-nest video per day for the bee which was most central on day one in each microcolony and second, all bees during the recovery timepoint dyadic testing. Behavioral sequences can reveal structure that is not apparent from analyzing the frequency or duration of individual behaviors alone. While behavioral durations did not differ between groups, we found that transition probabilities for the in-nest bees approached significance in the treatment but not acclimation or recovery periods. This indicates that heat influenced the “grammar” of behaviors occurring in the nest during heat-treatment. While there were no in-nest differences in behavioral transitions between groups during the recovery period, we found significant differences in the dyadic bees, indicating that dyadic behavioral testing and in-nest assays may complement but not fully replicate each other.

To better understand the transcriptomic impacts associated with these changes, we next performed bulk RNA-sequencing of the brain at the recovery timepoint following dyadic testing. The direct transcriptomic impacts of critical maximum temperatures, at which insects show muscle spasms, have been well studied. In social insects, this short-duration high heat profoundly impacts protein homeostasis, reactive oxygen species production, autophagy, energy metabolism, and more [12]. Less is known about more ethologically relevant temperature exposure, and there has been little focus on recovery timepoints. We collected brain tissue following the overnight recovery period to better understand the lasting, rather than direct, effects of heat-treatment.

Our treatment groups were well-separated via hierarchical clustering, i.e. gene expression patterns were more similar between samples within group than across group. Other exploratory DEG analysis of heat-treated bees maintained their bees at high heat for a number of hours or until heat stupor, and found between roughly 225 and 450 DEGs [56,57], while our 6-day heat treatment yielded 2,385 DEGs. On one hand, given the duration of this manipulation, which allows for both the accumulation of and multiple waves of transcriptomic responses, and the widespread behavioral differences that were maintained throughout the duration of heat-treatment, widespread gene expression differences are expected. On the other hand, behavioral recovery within an overnight recovery period despite differential expression of 25% of a genome is quite incredible. Paired with the behavioral recovery data, this genomic data supports further exploration of different recovery timepoints following heat-treatment.

Our DEG analysis revealed widespread differences in protein homeostasis, RNA metabolism, chromatin reorganization, lipid signaling, and neuronal function. For example, the RNA helicases DDX20-like and mov10.B1 were upregulated, as was PTGR1, involved in the metabolism of arachidonic acid-derived lipid mediators[39]. In contrast, ZFP37-like, associated with chromatin organization[40], and KCNIP1, which contributes to neuronal excitability[41], were downregulated. These results reveal a substantial transcriptional response that persists after temperatures return to baseline.

Heat shock and protein (HSP) homeostasis expression during heat exposure are fairly well characterized in the literature. Heat-treatment can cause protein misfolding, and HSPs facilitate appropriate refolding, chaperoning, and degradation[58,59]. Heat shock protein expression follows a non-linear increase trajectory relative to stressor onset, which is typically transient, lasting up to a few days[60]. For example, during a 38C treatment, heat shock cognate 70 expression in bumblebees was significantly increased at 2, 6 and 24h timepoints, but not at 48h[61], suggesting that heat shock cognate 70 is an acute responder to heat onset but tapers throughout longer term heat exposure. Thus, while the majority of heat stress explorations in social insects show increases in the expression of various HSPs at their acute heat timepoints [12], we expected to see decreased HSP expression by the end of our heat-treatment and at the recovery timepoint. In line with this, we found downregulation in the HSP10, 40, 60, 70, 83, and 90 families (but see also HSP27, Supplemental table 2), and our most significant DEG was the downregulated DNAJc17, which is an HSP40 co-chaperone. While these initial protein homeostasis genes were downregulated, we did find upregulation in genes related to lysosomal maintenance (Vha16) and glycoprotein degradation (AGA) among our most significant DEGs. These findings, in conjunction with module discoveries below, highlight the role of secondary protein homeostasis genes in recovery from heat-treatment.

Our WGCNA analysis revealed 13 gene modules, each roughly half composed of DEGs. Thus, heat exposure alters gene expression across a largely preserved gene co-expression profile, while selectively affecting the organization of some gene modules. Preservation analysis revealed a spectrum of modules that were moderately to highly preserved between groups. Using KEGG pathway enrichment analysis on the most preserved module revealed that gene co-expression profiles related to multiple types of signaling are highly preserved between groups. Within the least preserved module, however, metabolic processing, glycosaminoglycan (GAG) degradation, and oxidative phosphorylation pathways were all overrepresented and primarily upregulated beyond control levels (but see beta-glucuronidase). Increased oxidative phosphorylation and metabolic pathway activities are expected in heat exposure due to both the direct physiological effects of heat-treatment and several days of increased locomotor activity. Increased temperatures cause an increase in metabolic demand in bumblebees[9], which in turn is associated with decreased lifespan[62]. GAGs are components of extracellular matrix proteoglycans and are known to interact directly with HSP70, likely mediating its membrane-bound or extracellular activity [63]. Extracellular HSPs play a role in cellular communication during stressors [64], and this upregulation of GAG degradation machinery may signal a decrease in stress signaling throughout recovery, but this is yet to be verified. Ultimately, our transcriptomic results reveal widespread changes in gene expression in areas of protein homeostasis, metabolic processing, and oxidative phosphorylation associated with heat-treatment.

This study highlights striking behavioral responses to heat-treatment in *B. impatiens* workers, and suggests that collective social behavior can recover rapidly following heat exposure, even as widespread transcriptional differences persist in the brain. Several aspects of our experimental design define the scope of these findings and point to important directions for future research. First, while worker microcolonies are well-validated experimental models [17], they do not capture the full social dynamics of an intact colony, in which interactions among workers, the queen, developing brood may shape responses to environmental stress. Extending these studies to complete colonies will be important for determining how heat exposure affects colony-level organization and function. Second, our heat paradigm exposes bees to constant 34°C heat for six days. This provides a controlled means of investigating sublethal heat exposure, but natural heatwaves involve daily temperature fluctuations and variable durations of elevated temperatures. These variations in temperature may influence physiological responses, particularly the expression of HSPs, and should be incorporated into future studies. Finally, our transcriptomic sampling at the recovery timepoint may reflect a physiological recovery from heat, or may reflect carry-over transcriptional changes from the heat treatment. Targeted validation of candidate genes with sampling throughout heat-exposure and recovery will help resolve the dynamics of these transcriptomic responses.

Our findings also raise important questions about the relationship between short-term behavioral recovery and the longer-term consequences of heat exposure for colony function. In bumblebees, colony longevity and health depends on the coordinated activity of workers, who perform essential tasks including foraging, caretaking, guarding against intruders, hygienic activities, and thermoregulation. Disturbances in any one of these tasks upsets a delicate balance and can place the colony at risk. Although the rapid recalibration of social network properties at the end of a heatwave suggests considerable behavioral plasticity, it remains unclear whether this recovery translates into restored colony function. Heatwaves, which can range from days to multiple weeks in extreme cases, can comprise a significant portion of an individual *B.impatiens* worker’s lifespan, and an even larger proportion of the 16-day developmental period[65] of brood. Brood raised under elevated temperatures develop more quickly [65] and emerge at smaller body sizes [66,67]. These developmental changes may have downstream impacts for worker behaviors and performance. Smaller body sizes are associated with lower pollen carrying capacity[68], increased desiccation risk during future heatwaves[69], and less effective brood nursing[70]. Thus, even when adult workers recover their typical patterns of social interaction following heatwave, effects on brood development and the performance of emerging workers could propagate across successive waves of eclosing workers and ultimately influence colony fitness.

As heatwaves become more frequent and persistent under climate change, understanding their effects requires looking beyond immediate physiological impacts or mortality to considering how they reshape behaviors and their underlying neural processes. Here, our findings demonstrate that sublethal heat exposure can disrupt collective behavior while producing neural transcriptional changes that persist beyond the apparent behavioral recovery period. This divergence highlights the importance of considering both behavioral and molecular timelines when evaluating the responses of social insects to environmental stress. Ultimately, understanding how environmental stress affects the relationship between individual physiology and collective behavior will be essential for predicting the resilience of social animal systems to climate change.

## Acknowledgements

The authors would like to sincerely thank Amitha Konanki for her assistance in data annotation, as well as Dr. Carlee Toddes, Dr. Simon Nilsson, Dr. Osama Ahmed, Ashley Baker, and Kristen Drummey for their thoughtful comments on the manuscript. We also thank Dr. Alex Zevin and the team at the Fred Hutchinson genomics core for their technical assistance during our RNA-sequencing experiments. We would like to thank all Wang Lab members for their support and feedback on figures.

## AI use statement

We used AI tools to assist with generating and troubleshooting Python/R code. All code and scientific content was reviewed and finalized by the authors, who take full responsibility for the content.

## Supplemental Figures

**Figure S1.**
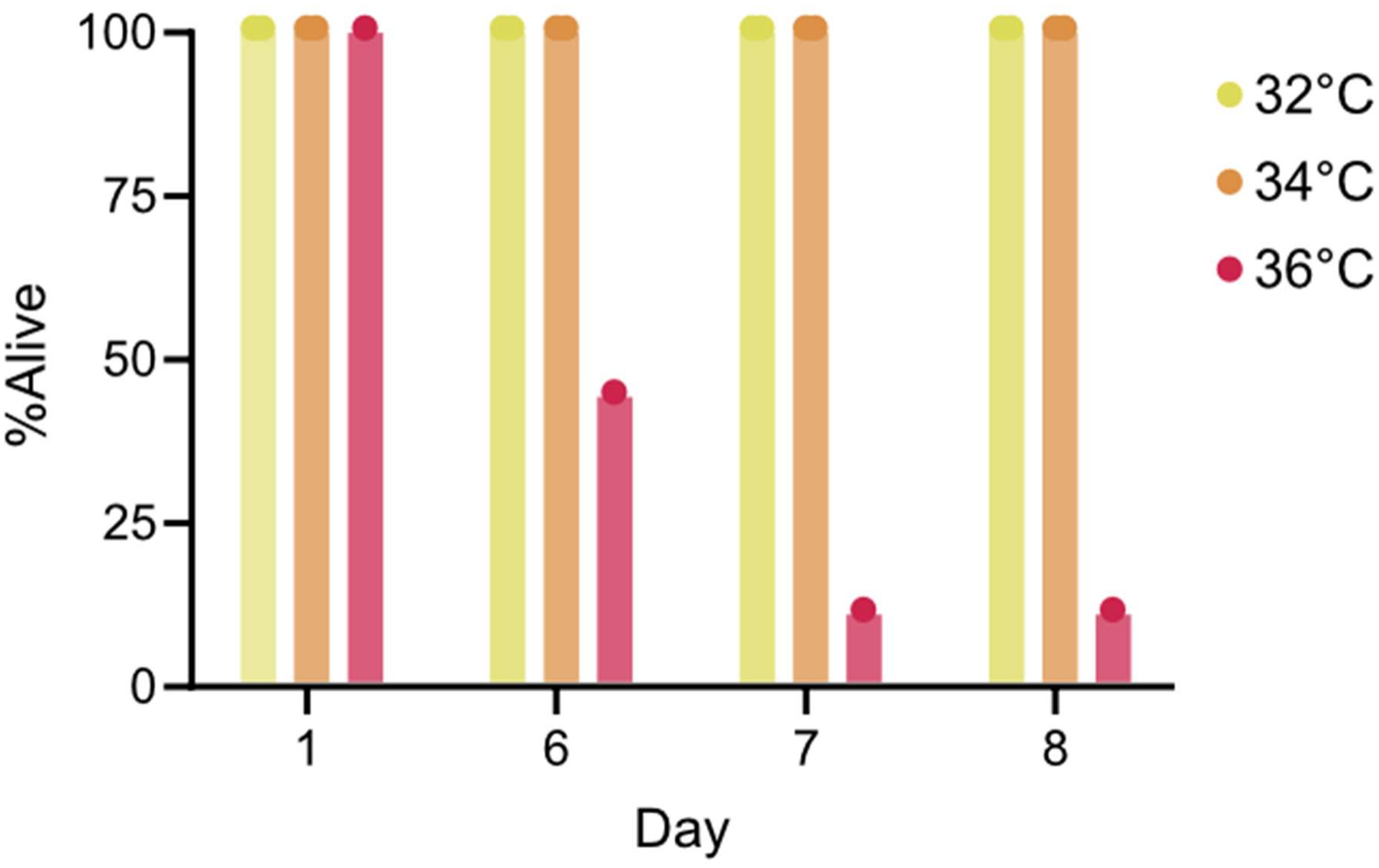
Mortality data from worker bumblebees housed for 8 days at 32C, 34°C, or 36C. We aimed to test bees at their maximum sub-lethal temperature (34°C), which can be calculated and replicated for novel species and bees acclimatized to different geographical locations.

**Figure S2.**
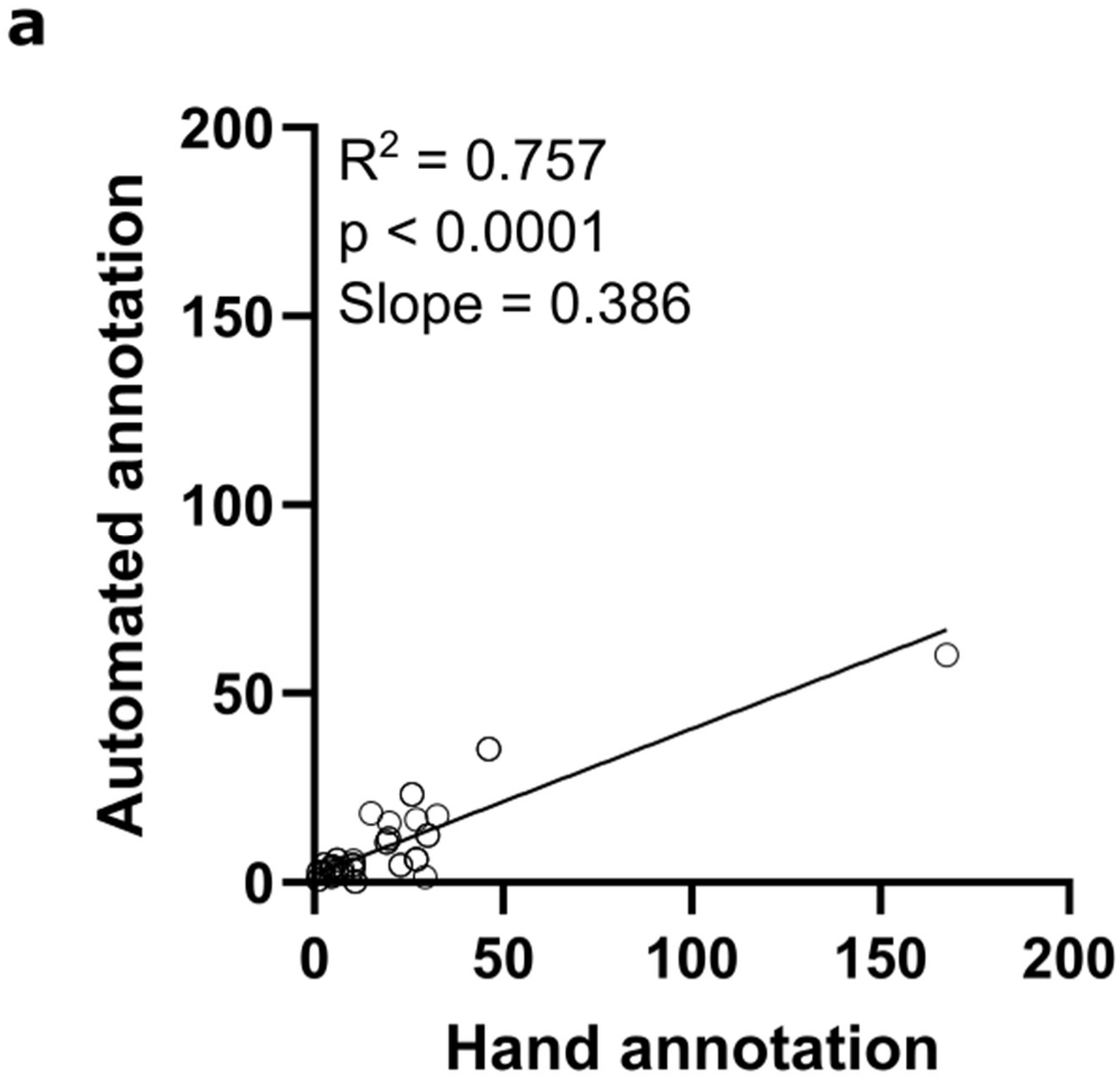
Hand annotation strongly positively correlates with machine annotation. (a) Plot of total seconds of antennation as scored by hand in Boris versus automatically scored via the computational pipeline.

**Figure S3.**
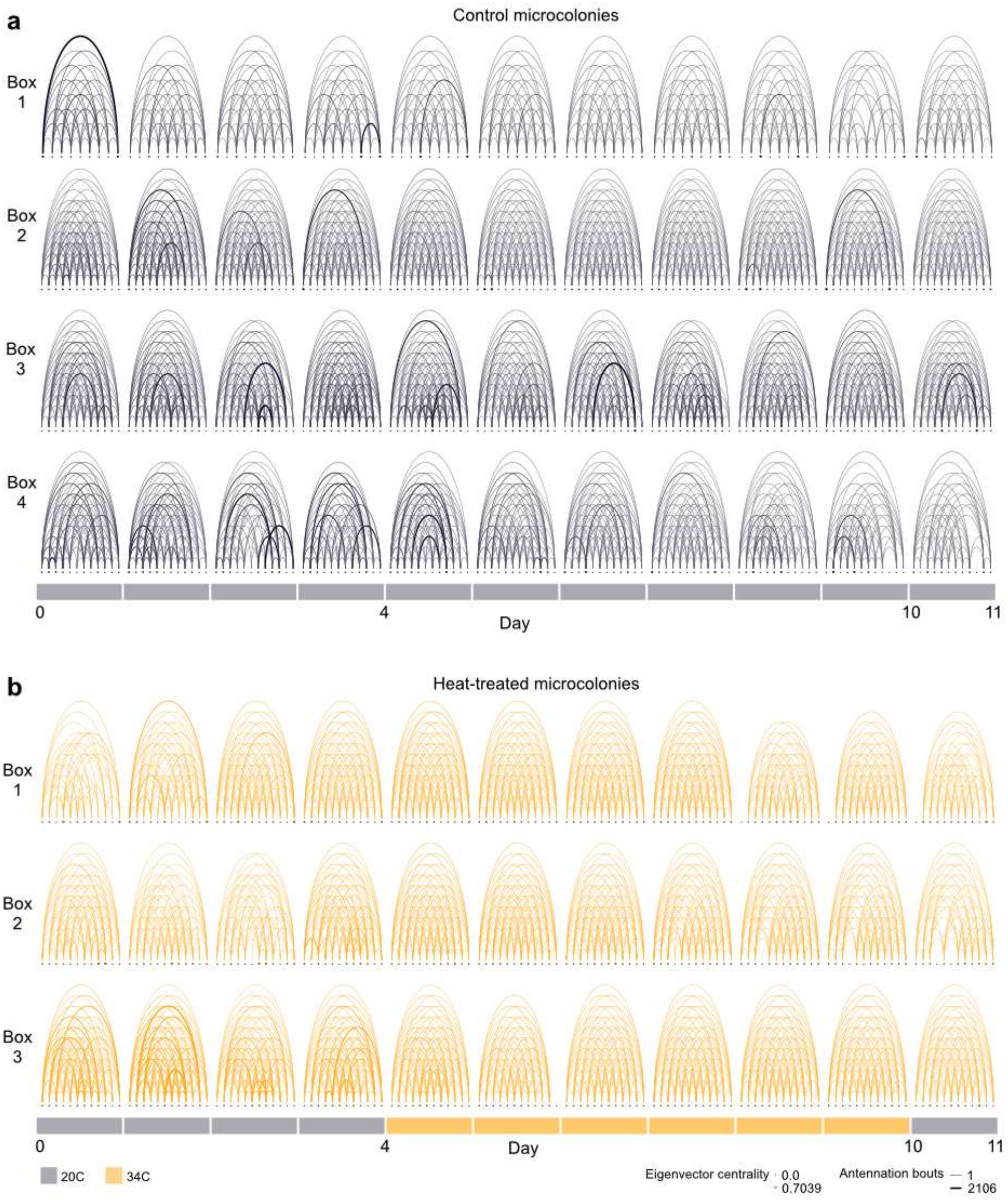
Arch plots for all SNA boxes and days. (a) Blue arches represent the control group, (b) orange arches represent the heat-treated group. Colored lines under each group represent the temperature bees experienced on that day. Dots represent individual bees, their size represents their eigenvector centrality, and connecting lines are scales with the number of times they interacted with another bee.

(See supp files) Figure S4. Increased locomotion during heat treatment is visible by eye. (a) overhead videos of the same microcolony of bees at 20c (left) versus 34C (right). Both videos are at 1x speed.

**Figure S5.**
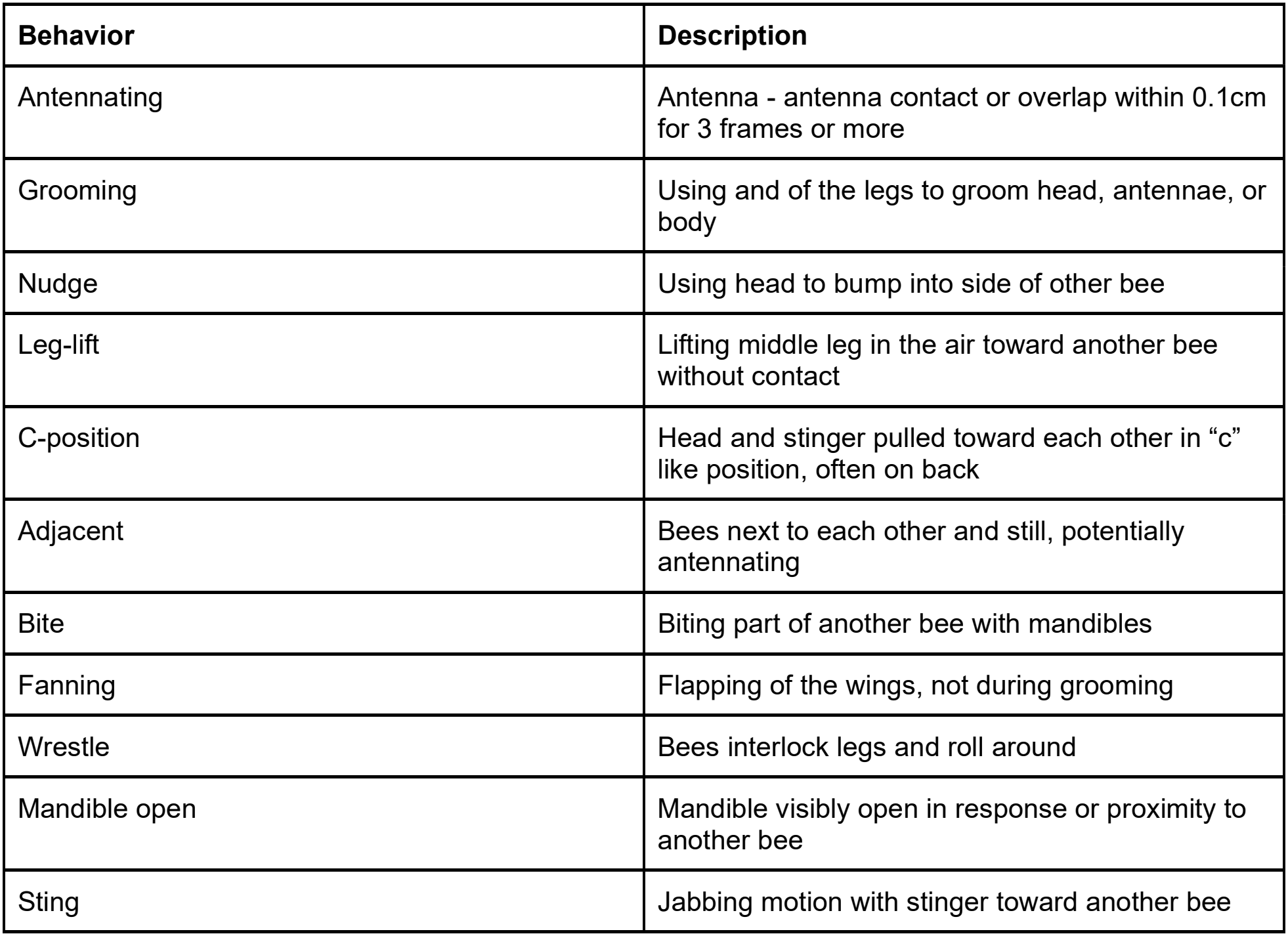
Ethogram. (a) Table of behavior names and ethogram descriptions.

(See supp files) Figure S6. Examples of all scored behaviors. (a) video clips at 1x speed followed by a slow motion clip for each behavior that was hand annotated.

(See supp files) Figure S7. RNAseq DEG data. (a) Table of all genes identified, their raw counts per bee, and associated statistics including log fold change and adjusted p-value.

